# Neighbors Matter: Congeneric *Solanum* species co-occurrence reshapes the eggplant pest complex and reveals (−)-β-caryophyllene as a *Leucinodes orbonalis* oviposition deterrent

**DOI:** 10.64898/2026.12.27.776949

**Authors:** Rituparna Ghosh, Kankan Datta, Gauri Binayak, Dnyaneshwar M. Firake, Shailesh K. Tiwari, Ashish Deshpande, Sagar Pandit

## Abstract

**BACKGROUND:** Co-occurring plant species can influence herbivore abundance and host selection through differences in their chemical traits. We investigated whether co-occurrence of eggplant (*Solanum melongena*) with its four commonly cooccurring congeners potato, tomato, turkey berry, and poison berry affects its pest complex and reveals agriculturally useful volatile traits.

**RESULTS:** *Solanum* spp. co-cultivation significantly reduced eggplant’s shoot infestation by the eggplant shoot and fruit borer (*Leucinodes orbonalis*) from 51.33% to 10.26% and leaf damage by ash weevil (*Myllocerus* spp.) from 50.28% to 26.79%. Conversely, whitefly (*Bemisia tabaci*) infestation increased, whereas tobacco cutworm (*Spodoptera litura*) and red spider mite (*Tetranychus urticae*) infestation levels remained unaffected. Foliar chemical profiling revealed distinct volatile compositions of the five *Solanum* species. Multivariate and regression analyses of chemical profiles and pest abundances identified (−)-β-caryophyllene, detected in foliar extracts and emissions of potato and tomato but not in preferred hosts, as a potential *L. orbonalis* oviposition deterrent. Multiple-choice assays using intact plants and foliar extract-complemented artificial plants revealed oviposition preferences resembling field observations. Furthermore, foliar complementation with (−)-β-caryophyllene reduced *L. orbonalis* ∼90% oviposition on eggplant, turkey berry and potato, validating its deterrent activity.

**CONCLUSION:** *Solanum* spp. co-occurrence reshapes the eggplant pest complex. (−)-β-Caryophyllene is a promising eco-friendly molecule for *L. orbonalis* management. The contrasting responses of different pests highlight ecological trade-offs associated with crop diversification and emphasize the importance of considering broader pest communities when developing semiochemical-based integrated pest management strategies.

## 1. Introduction

Eggplant (*Solanum melongena*; Sm), a staple vegetable in many tropical and subtropical regions, represents a crop of both economic and nutritional significance ^1,2,3,4,5^. Its bioactive compounds contribute to various health benefits, such as antioxidant, anti-inflammatory, antidiabetic, and cardioprotective effects^6,7^. This crop is often cultivated along with its congeners, potato (*S. tuberosum*; Stu) and tomato (*S. lycopersicum*; Sl)^8,9^. In addition to crops, wild turkey berry (*S. torvum*; Sto) and poison berry (*S. indicum*; Si) commonly grow in and around the eggplant fields^10,11^. Specialists, eggplant shoot and fruit borer (*Leucinodes orbonalis*; Lo) and ash weevil (*Myllocerus* spp.; Ms), and generalists, whitefly (*Bemisia tabaci*; Bt), tobacco cutworm (*Spodoptera litura*; Sli), and red spider mite (*Tetranychus urticae*; Tu) form the common pest complex of Sm^12^. Lo is the major pest in this pest complex and severely hinders yield, causing fruit losses ranging from 50-70% under normal conditions, and upto 95% under favorable conditions^13,14^. Lo readily infests Sm and Sto under natural conditions. Ms infests Sm leaves during dry, humid conditions. The generalists, Sli, Tu and Bt, infest all the mentioned *Solanum* spp. Thus, except Ms, all others infest some or all of the above species and switch hosts during their life cycles^12,15^.

Current management strategies for this pest complex rely heavily on pesticides, which harm the environment and pose serious health risks to consumers^16,17,18,19^. Other Lo management practices include germplasm screening^20,21^, biorational compound application^22,23,24^, biocontrol by natural enemies^13,25^, and integrated pest management (IPM)^26,13,27,28,29^, face challenges of pesticide resistance, environmental impact, and limited durability of control measures^30,31,32,33^.

Mixed culture systems typically combine taxonomically distinct plants, in which differences in morphology and chemistry often alter herbivores’ host-species perceptions by confounding their olfactory environments^34,35^. They disrupt the host-location cues or introduce repellent volatiles from neighboring plants^36^. For instance, mixed cultures of Sm with coriander, marigold, and fennel reduced Lo infestations^37,38^, suggesting neighbors influence pest abundance. We serendipitously observed differential occurrences of the Sm pest complex members on the above *Solanum* spp.^39,40,41,42^. It is known that such closely related species’ co-occurrence can reduce broad differences while retaining variation in ecologically relevant traits, including volatile chemistry^43^.

Here, we investigated whether diversification of Sm with its commonly co-occurring congeners could reshape its pest complex and reveal agriculturally useful volatile traits. We first compared the natural occurrence of five major Sm pests under monoculture and mixed-culture conditions. To explore the chemical basis of differential host preferences, we characterized the foliar extract profiles of the five *Solanum* species and examined their associations with pest abundance. Focusing on Lo, the major pest of Sm, we conducted behavioral assays using intact plants and foliar extract-complemented artificial plants to assess the contribution of plant chemistry to oviposition preferences. We further identified and experimentally validated an oviposition deterrent against Lo. Through this approach, we demonstrate how congeneric crop diversification can facilitate the discovery of agriculturally relevant semiochemicals while providing insights into the ecological trade-offs associated with managing a multi-species pest complex.

## 2. Materials and methods

### 2.1 *Solanum* field

Field experiments were conducted at the Indian Institute of Science Education and Research (IISER), Pune (18.547669° N, 73.807636° E). For monoculture, 25 Sm variety Kashi Taru were planted per block in four blocks, of which five plants per block (total 20 plants) were randomly selected for further analyses. For mixed culture, Sm, Stu variety Indor 3797, Sl variety Alpine, Sto, and Si were planted in a randomized complete block design. The mixed culture experiment consisted of four blocks, each containing five individuals per species (20 plants per species across four blocks). In both mono- and mixed-culture blocks, 1 m interplant spacing was maintained [Fig. 1(A)].

**Figure 1.**
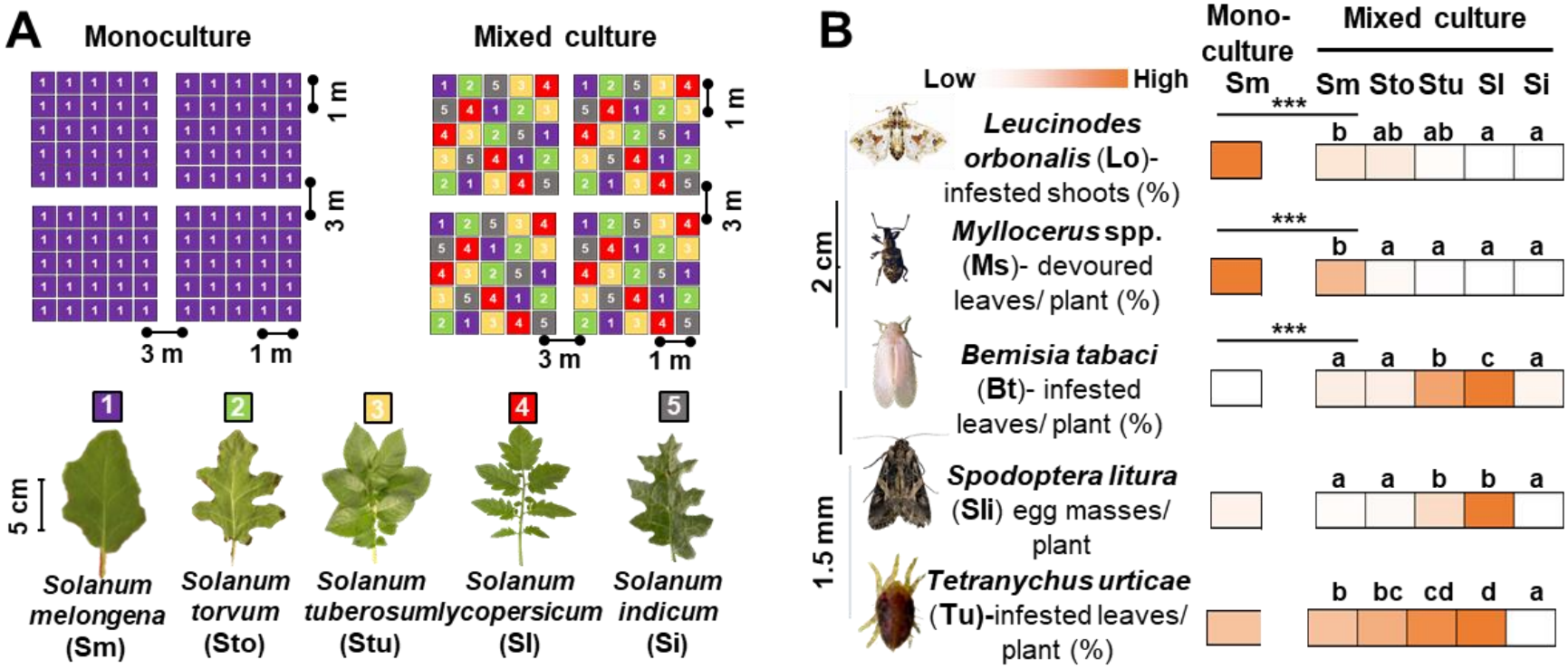
Eggplant pest complex shows differential host plant preference across co-occurring congeners of *Solanum* spp. (A) Monoculture vs. mixed culture [randomized complete block design (RCBD)]. Leaves of five *Solanum* species: eggplant (*S. melongena*; Sm), turkey berry (*S. torvum;* Sto), potato (*S. tuberosum;* Stu), tomato (*S. lycopersicum;* Sl), and poison berry (*S. indicum*; Si), and common eggplant pests: Lo, ash weevil (*Myllocerus* spp.; Ms), tobacco cutworm (*Spodoptera litura;* Sli), whitefly (*Bemisia tabaci;* Bt), and red spider mite (*Tetranychus urticae;* Tu). (B) Abundance of common eggplant pests in monoculture vs. mixed culture conditions. Lowercase letters represent significant differences (*P*≤ 0.05) determined using the Kruskal-Wallis test followed by Dunn’s *post hoc* test with Bonferroni correction; asterisks indicate significant differences determined using a two-tailed Student’s *t*-test (n= 20; **≡ *P*< 0.01; \*\*\**P*< 0.001).

### 2.2 Natural occurrence of Sm pests in the field

Sm in monoculture and mixed culture with Stu, Sl, Sto, and Si was screened for natural occurrences of Lo, Ms, Bt, Tu, and Sli. Lo infestation was quantified using the percentage of leaves bearing eggs, the number of eggs per plant, and the number of infested shoots. Ms infestation was estimated as the percentage of damaged leaves per plant. Bt and Tu infestations were quantified as the percentage of infested leaves per plant. Sli infestation was estimated from the number of egg clutches deposited per plant under monoculture and mixed culture conditions.

### 2.3 Characterization and quantification of foliar extract

Compounds were extracted using the solvent extraction method^44^. GC-MS-grade dichloromethane (Rankem, India), containing nonyl acetate (11.81 μmol/ L) as an internal standard, was used for extraction (henceforth, “foliar extracts”). Fully expanded five- to six-day-old leaves from each of the five different species were collected during the Lo peak oviposition period^45,46^ (21:00–01:00 h). Leaves were then kept immersed in extraction solvent for 30 minutes with gentle rolling. This short extraction period effectively recovered more volatile compounds while limiting the extraction of less volatile constituents^45^. Leaves were discarded, and foliar extracts were further dehydrated using anhydrous sodium sulfate (Sigma-Aldrich) and concentrated to 1 mL in the Centrivap vacuum concentrator (Labconco, USA) at 4°C. Following the incubation at -80°C overnight to precipitate high molecular weight lipids, the supernatant was further concentrated to 250 μl^45^.

For compound identification and quantification, leaf extracts were injected into a 7890B GC independently coupled to a 7000D triple quadrupole mass spectrometer (MS) and a flame ionization detector (FID) (Agilent Technologies, India). With a constant flow of 2.0 mL/ min helium (99.999% purity) as carrier gas, compounds were propelled forward through the column. The GC oven program was set as follows: a five min hold at 40°C, then a ramp to 180°C at 5°C/min, followed by a ramp to 280°C at 20°C/ min, then a 5 min hold. For MS and FID, electron-impact ionization at 70 eV and scanning m/z 30-600 at a scan speed of 7 cycles/ sec were used. Five replicates were analyzed per species.

### 2.4 Headspace volatile sampling by solid-phase microextraction (SPME)

Plant-emitted volatiles were collected using a 24-gauge divinylbenzene/ carboxen/ polydimethylsiloxane SPME fiber (Sigma-Aldrich). A potted *Solanum* plant with five-six fully expanded leaves was placed in a glass jar (60 cm h x 60 cm ID) with a one cm diameter hole at the center of the glass lid for SPME needle insertion and a one mm diameter hole five cm inside the periphery for ventilation. The SPME needle was allowed to sample the plant headspace for one hour. Plant-less pots were used as blanks. Compounds detected in blanks were omitted from the analysis. SPME collections of five plants per species were analyzed by GC-MS using the previously described method^45^.

### 2.5 Insects

Lo eggs and larvae were collected from the Sm fields in and around Pune and maintained in small ventilated polypropylene containers [(l) 30 cm× (b) 20 cm× (h) 10 cm] inside a climate chamber (26± 1°C temperature, 65± 5% relative humidity, 16 h light and 8 h dark photoperiod)^45^. Adults from the third generation of this culture were used in the choice assays.

### 2.6 Lo preference assays

#### 2.6.1 Choice assays to determine host factors influencing Lo females’ oviposition preferences

Oviposition assays were performed on two-month-old potted plants (800 cm^3^ pots) having five-six fully expanded leaves in the climate chamber. Plants with leaf surface area (abaxial + adaxial) of 500± 50 cm^2^ were chosen for assays. For the multiple-choice assay, one plant of each species was used per assay, along with one artificial plant (AP). AP was made from Whatman filter paper (grade 237, equivalent to grade 3 CHR; Sigma-Aldrich, India) leaves, as described by Ghosh *et al*. (2023)^45^. It had a similar leaf surface area of 500 ± 50 cm^2^. Plants were placed 30 cm apart in a nylon-mesh (160 μm) tent. For the no-choice assay, five potted Sm plants were arranged similarly. The plants were simultaneously presented to a gravid Lo female (mated 18-24 h before the experiment) for 10 h in the dark. 10% (w/v) aqueous sucrose solution was provided to females as food on a cotton swab. To avoid positional bias, assays were repeated 20 times, each time with a different randomized plant arrangement. A different female was used for every assay. The total number of eggs deposited on each plant was counted at the end of each assay.

#### 2.6.2 Choice assays using host foliar extract-complemented APs to determine the influence of foliar extract on Lo females’ oviposition preferences

To determine whether the foliar extracts contain volatiles responsible for Lo’s differential host preference, they were complemented to APs^45^. For different assays, different APs were used. APs were complemented with the foliar extract of one of the five species. Solvent-complemented APs were used as controls. The foliar extract of each variety was applied to the leaves of different APs, ensuring that 1 g of leaf extract was applied to 1 g of filter paper. The solvent was allowed to evaporate for 10 minutes at room temperature before Lo females were released into the assay chambers. Plants were placed 30 cm apart, as in the previous assay. To avoid positional bias, assays were repeated 20 times, each time with a different randomized plant arrangement. The Lo females were provided with a 10 h dark period for oviposition. The total number of eggs deposited per plant was recorded after the assay.

#### 2.6.3 Dual-choice assays to test the putative repellent, (−)-β-caryophyllene’s effect on Lo females’ oviposition preference

(−)-β-caryophyllene was obtained from Sigma-Aldrich. Assays were conducted using solvent- and (−)-β-caryophyllene -complemented *Solanum* plants. Two-month-old healthy potted plants with leaf surface areas (500 ± 50 cm^2^) were used. In every assay, two plants of the same species were used. All leaves of one plant were complemented with (−)-β- caryophyllene (13.5 nmol g^-1^; diluted in its solvent) and the control with solvent. 20 assays were conducted for each *Solanum* spp. using different females. Total number of eggs laid on each plant during the assay period was recorded.

### 2.7 Statistical analyses

In the field studies, observations from each block were analyzed. The homogeneity of quantitative data was assessed using Levene’s test. Homogeneously distributed data were analyzed using one-way ANOVA, and statistical significance was determined using Tukey’s *post hoc* test (*P*≤ 0.05). Normal non-homogeneous data were analyzed using Welch ANOVA and the Games-Howell *post hoc* test (*P*≤ 0.05). Non-parametric data were analyzed using the Kruskal-Wallis test and Dunn’s *post hoc* test with Bonferroni correction (*P*≤ 0.05). Quantities of compounds not detected [denoted as ND in Table S1] were set to zero.

To assess whether natural infestation and insect visits were correlated with the host volatiles, multiple linear regression (MLR) analysis was performed using GraphPad Prism (ver. 11.0.0). Standardized regression coefficients (*β*) were calculated to assess the directions and magnitudes; significance was determined using a two-tailed test (*p* ≤ 0.05). To assess how the foliar extract compounds influence insect visit preference, partial least squares (PLS)-triplot was performed using the volatiles detected and identified in GC-MS-FID analysis, in python (ver. 3.10.12) using scikit-learn package (ver. 1.3.0).

## 3. Results

### 3.1 Sm pest complex shows a differential preference across five *Solanum* hosts in monoculture and mixed culture

Diversification significantly reduced infestation and oviposition by the specialist Lo on Sm [Fig. 1(B), Fig. S1(A)-(C)]. The percentage of Lo-infested shoots decreased from 51.33 ± 2.26 under monoculture to 10.26 ± 2.38 under mixed-culture conditions. Similarly, both the percentage of leaves bearing Lo eggs and the number of Lo eggs per plant decreased significantly under mixed-culture conditions (58.36 ± 4.90 and 15.05 ± 1.58, respectively) compared with monoculture (77.11 ± 2.31 and 23.15 ± 0.85, respectively). Infestation by the other specialist pest, Ms, also decreased significantly, with the percentage of infested leaves per plant declining from 50.28 ± 2.18 under monoculture to 26.79 ± 4.19 under mixed-culture conditions [Fig 1(B), Fig. S1(D)]. In contrast, Bt infestation showed significant induction on Sm in mixed culture (9.99 ± 2.68, % of infested leaves/ plant) compared to monoculture (1.60 ± 0.49) [Fig. 1(B), Fig. S1(E)]. The other two generalists, Sli and Tu, did not show any significant change across monoculture and mixed culture [Fig. 1(B), Fig. S1(F)-(G)].

In mixed culture conditions, Lo infestation was the highest on Sm (10.26 ± 2.38 % of Lo-infested shoots), intermediate on Sto (8.38 ± 2.43) and Stu (1.42 ± 0.6), and lowest on Sl (0) and Si (0). Lo eggs (%) and Lo eggs/plant also followed a similar trend in mixed culture, with Sm showing maximum occurrence (58.36 ± 4.90 and 15.05 ± 1.58, respectively), followed by Sto (36.38 ± 3.57 and 14.40 ± 1.44, respectively), Stu (4.31 ± 1.29 and 0.70 ± 0.22, respectively), with Sl and Si not showing any oviposition. A similar pattern was observed for Ms in Sm, Sto, and Stu (% of Ms-infested leaves/plant: 26.79 ± 4.19, 2.33 ± 0.79, 0.42 ± 0.29, respectively), with Sl and Si showing no infestation. Sli, Bt, and Tu showed greater infestation on Sl (2.00 ± 0.33 Sli egg masses/ plant; 67.76 ± 4.04 % of Tu-infested leaves/plant and 63.30 ± 3.76 % of Bt-infested leaves/plant) and Stu (0.55 ± 0.11 Sli egg masses/ plant; 60.60 ± 3.51 % of Tu-infested leaves/plant and 44.91 ± 2.94 % of Bt-infested leaves/ plant) than others [Fig. 1(B), Fig. S1(A)-(G)].

### 3.2 Foliar extract compositions vary between *Solanum* species

A total of 35 compounds were detected from the leaf extract of five *Solanum* species used in this study [Fig. 2(A), 2(B), Table S1]. Majority of the detected compounds belonged to four chemical classes: C6 alcohols and aldehydes (green leaf volatiles; GLVs), C9 alcohols and aldehydes, terpenes and their derivatives, and benzene derivatives. Sm, Sto, Stu, Sl, and Si blends contained 13, 11, 10, 16, and 6 compounds, respectively. Sl exhibited the greatest volatile content, 293.65 nmol g^-1^, compared to the other four species: Sto (188.85 nmol g^-1^), Sm (79.24 nmol g^-1^), Si (58.84 nmol g^-1^), and Stu (55.24 nmol g^-1^).

**Figure 2.**
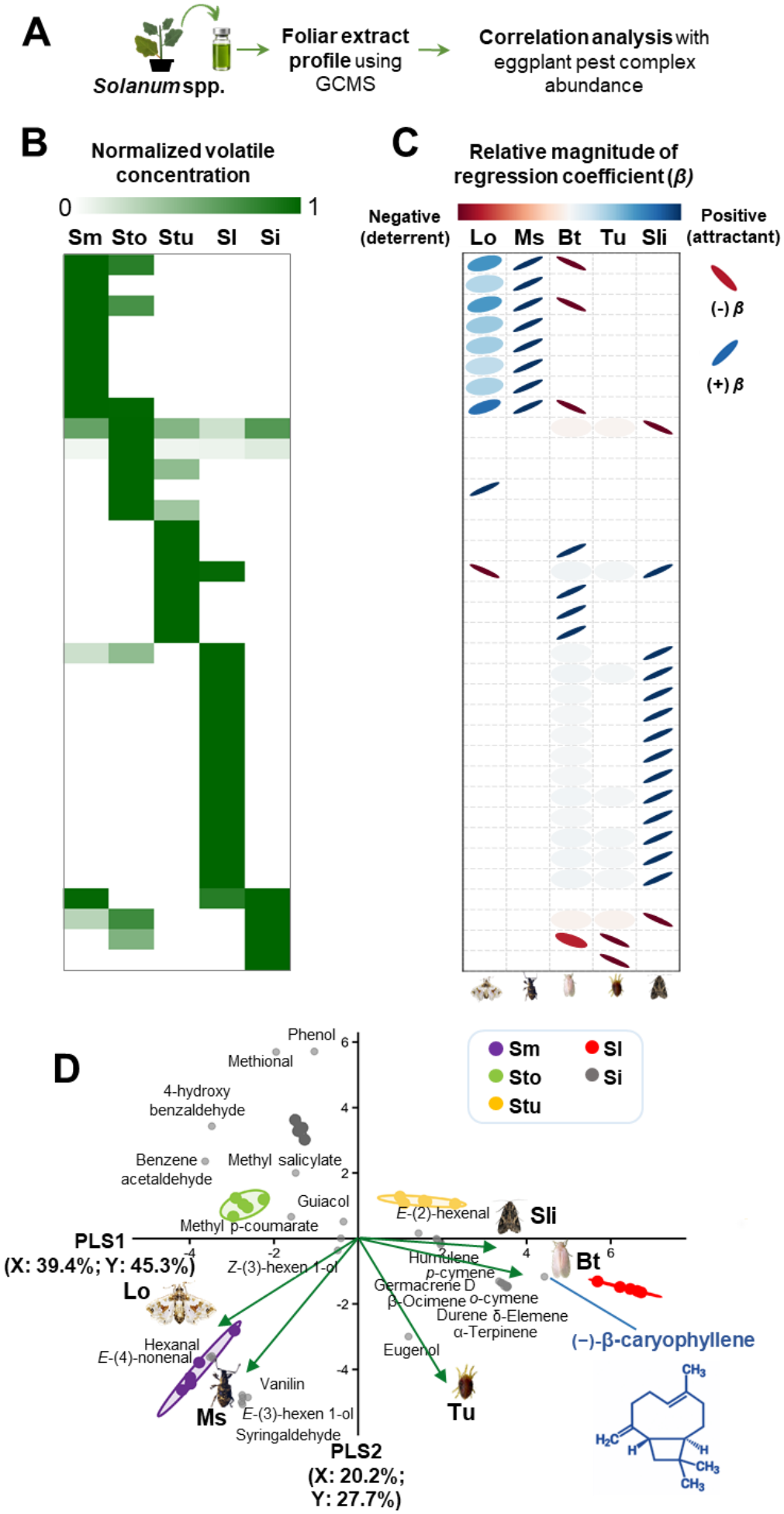
Foliar extract profiles of *Solanum* congeners and their associations with Sm pest complex abundance reveal (−)-β-caryophyllene as a candidate oviposition deterrent against Lo. (A) Schematic showing experimental workflow. (B) Heatmap comparing foliar extract profiles. The highest concentration of any compound is considered as one, and all other concentrations are adjusted to that. (C) Summary of multiple linearized regression between natural occurrence (dependent variable) and compounds (independent variables). Only significant correlations (*P* < 0.05) are shown. (D) Partial Least Squares (PLS) triplot showing the relationships between the five Solanum spp., different foliar extract compounds, and different pest abundances.

Only two compounds, benzene acetaldehyde and methyl salicylate, were detected in all the *Solanum* spp. GLVs dominated the Sm blend, accounting for 24% of the total. This was the highest among the five studied species [Sto-6%; Stu-2%; Sl-2%; Si-1%]. Three GLVs, hexanal, (E)-3-hexen-1-ol, and (Z)-3-hexen-1-ol, were detected in the Sm extract, whereas other species contained only one GLV each [hexanal for Sto; (*E*)-2-hexenal for Stu; *(Z)*-3-hexenol for both Sl and Si].

Similar to GLVs, C9 compounds were prevalent in the Sm blend, constituting 9% of the total blend, the highest proportion among the five species studied. In contrast, the Sto blend contained a small amount of C9 compounds, accounting for 1% of its total. The remaining three species did not exhibit any compounds from this chemical class.

Benzene derivatives significantly contributed to the overall volatile blend of all the species examined. They accounted for 67%, 93%, 55%, 13%, and 90% of the total volatile blend in Sm, Sto, Stu, Sl, and Si, respectively. This chemical class accounted for the largest proportion of the volatile blend across all species except Sl. Furthermore, it’s worth noting that the common *Solanum* compounds mentioned earlier belong to this specific chemical class.

Two distinct classes of terpenes, namely monoterpenes and sesquiterpenes, along with their derivatives, were identified in the study. Interestingly, Sm, Sto, and Si did not exhibit any terpene presence. In contrast, 43% of the volatile blend of Stu comprised sesquiterpenes, with no detection of monoterpenes in this species. Conversely, the volatile blend of Sl was predominantly monoterpenes (76%), with sesquiterpenes accounting for 8%. (-)-β-caryophyllene was the sole terpene detected in both Stu and Sl, with concentrations of 13.7 ± 3.05 nmol g^-1^ and 13.48 ± 0.9 nmol g^-1^, respectively.

The only indole detected in this study was indole-3-acetaldehyde, observed in both Sto and Stu. Likewise, the sole thioether aldehyde identified was methional, found in Sto and Si.

### 3.3 Volatile composition influences Sm pest complex abundance

To identify individual volatiles associated with the herbivore’s preferences, volatile profiles and herbivore abundances were correlated [Fig. 2(C), Table S2]. Multiple linear regression (MLR) was used to examine association between volatiles and insect responses. At *P* < 0.05, 10 Sm volatiles showed a significant association with Lo; only (-)-β-caryophyllene was negatively associated (*β* = −0.1464, p = 0.0084). Bt was found to have the most significant associations with volatiles (Table S2). Out of these, (-)-β-caryophyllene was positively associated with its abundance (*β* = 0.2807, p = 0.0001). Partial least-squares analysis separated 35 GC-MS-identified compounds and the Sm pest complex abundance, positioning Lo and Ms opposite to Sli, Bt, and Tu abundance [Fig. 2(D), Table S3]. The first two PLS components cumulatively explained 59.51% of the variance in the volatile data and 72.93% in the insect-response data, with strong correlations between volatiles and insect abundance (PLS1: 0.95; PLS2: 0.82). Both Sm specialists Lo and Ms were aligned with the Sm cluster. (-)-β-caryophyllene had the highest positive loading on axis 1 and was directed opposite to the Lo and Ms abundances.

To test its emission, HS-SPME-GC-MS was conducted. (-)-β-caryophyllene was found to be emitted by Stu and Sl. No emissions were detected in Sm, Sto, and Si [Fig. 3].

**Figure 3.**
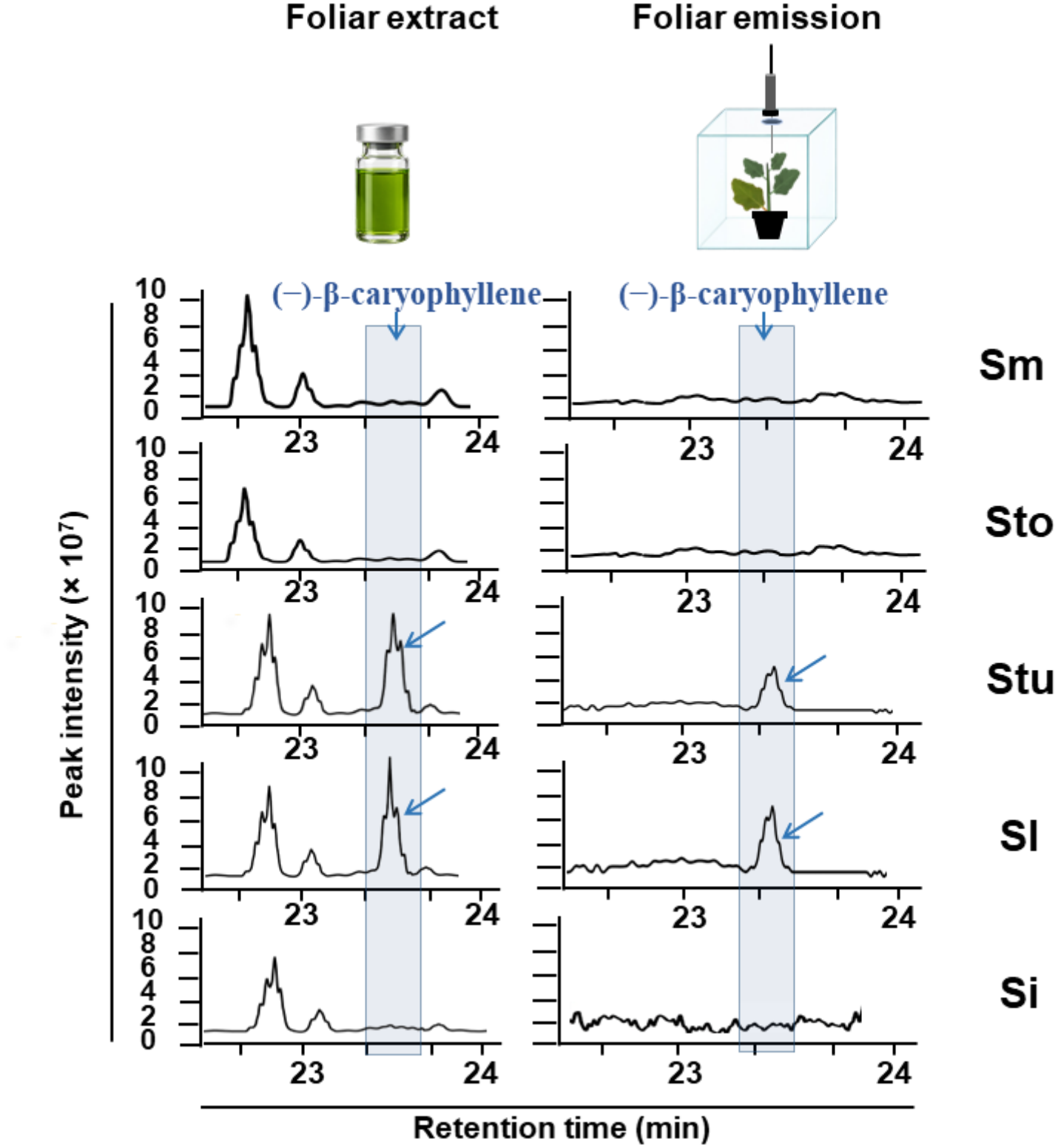
(−)-β-caryophyllene is emitted by Sl and Stu leaves, two less-preferred hosts of Lo. Representative GC–MS and SPME-GC-MS chromatograms from the leaf extracts and emissions.

### 3.4 Lo preferences mimic the field condition, in a controlled experimental setup

Lo oviposition followed a similar pattern in mixed-choice assays, as in the field, where Sm showed the highest oviposition (59.85 ± 3.84 eggs/plant), followed by Sto (16.50 ± 4.53) and Stu (2.00 ± 0.92). Sl and Si showed no oviposition. AP had 3.25 ± 1.37 eggs/plant on average [Fig. 4(A), Fig. S2(A)]. To test whether the plants’ foliar extracts are perceived by Lo adults, similar choice assays were conducted with foliar extract-complemented Aps [Fig. 4(B), Fig. S2(B)]. Lo oviposition was found to mimic the last two conditions, where Sm-extract-complemented APs had maximum eggs/ plant (56.50 ± 4.64 eggs/plant), followed by Sto (19.00 ± 4.83), and Stu (1.75 ± 0.91). Sl- and Si-complemented APs did not have eggs. Control AP showed 3.00 ± 1.05 eggs/ plant on average.

**Figure 4.**
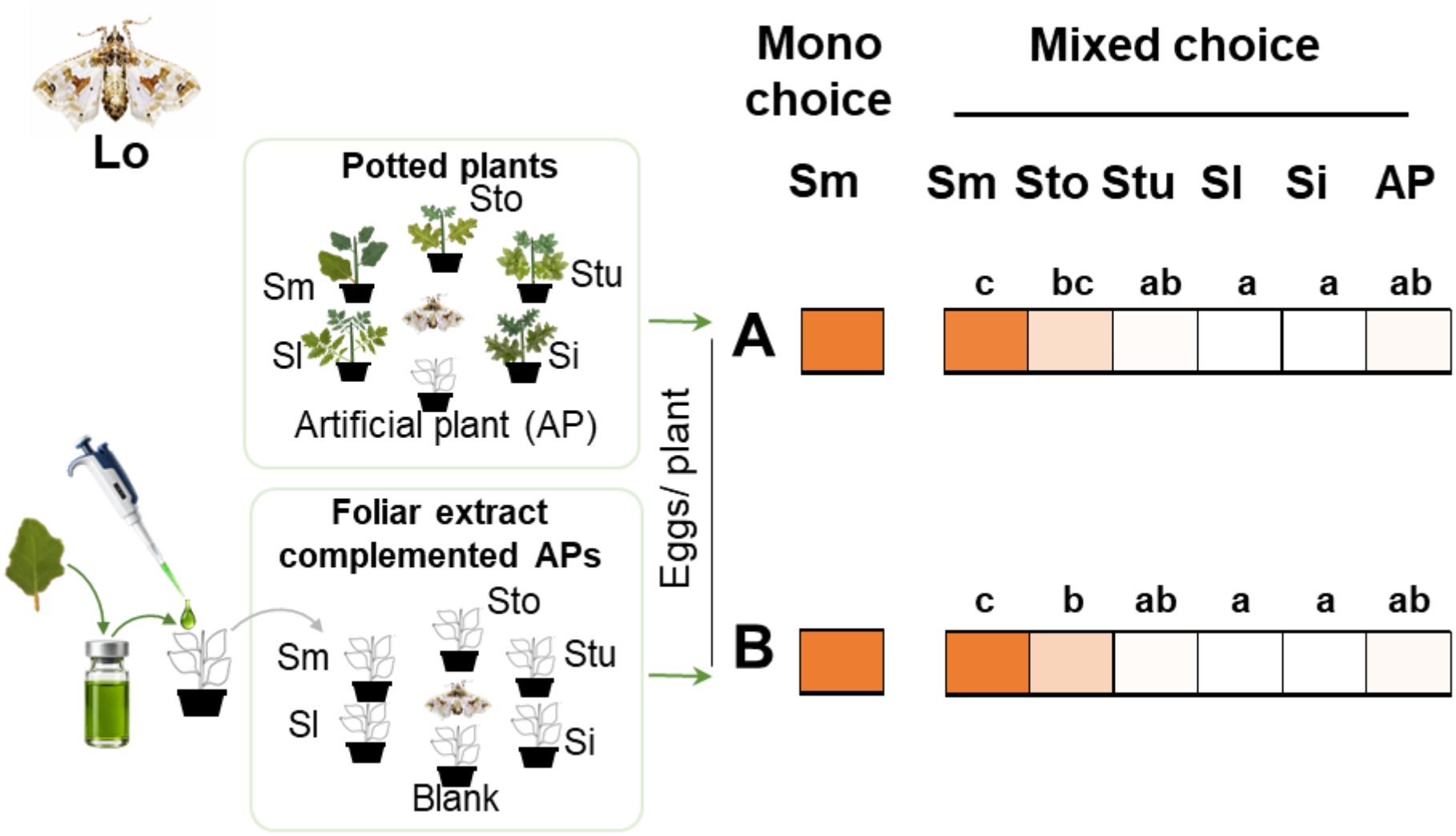
Lo oviposition mimics the field conditions in the controlled setup. (A) Eggs per plant (*X*^*2*^= 33, *P*< 0.0001) and (B) artificial plant (AP) complemented with foliar extract (*X*^*2*^= 54.04, *P*< 0.0001) in a controlled environment. Lowercase letters represent significant differences (*P*≤ 0.05) determined using the Kruskal-Wallis test followed by Dunn’s *post hoc* test with Bonferroni correction

### 3.5 (-)-β-caryophyllene reduces Lo oviposition

(-)-β-caryophyllene complementation on host plant Sm reduced Lo oviposition by 12.45-fold, where (-)-β-caryophyllene-complemented plants showed a significant reduction in Lo oviposition (2.00 ± 0.57 eggs/plant) compared to the solvent-complemented (24.90 ± 1.94 eggs/plant) ones [Fig. 5]. Similar results were observed for Sto (treatment: 0.20 ± 0.11; control: 16.55 ± 1.54) and Stu (treatment: 0.15 ± 0.08; control: 3.30 ± 1.11). Sl and Si showed little to no oviposition in both control and treatment conditions.

**Figure 5.**
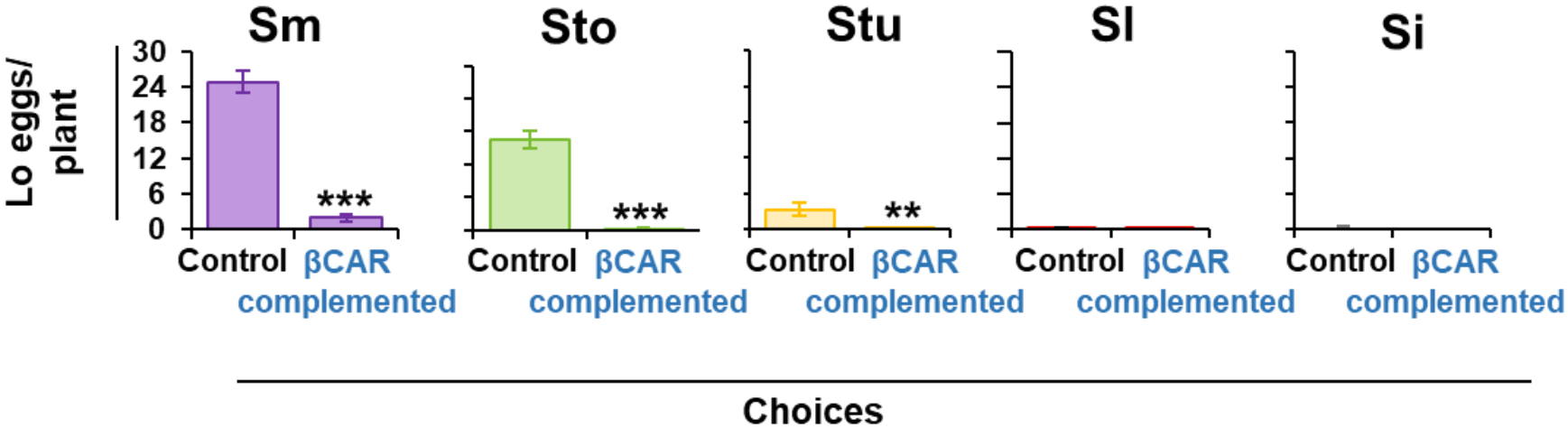
(−)-β-caryophyllene decreases Lo oviposition. Eggs per plant on control and (−)- β-caryophyllene-complemented plants. Asterisks indicate significant differences determined using a two-tailed Student’s *t*-test (n= 20; **≡ *P*< 0.01; \*\*\**P*< 0.001).

## 4. Discussion

Intercropping is a widely recognized IPM tactic that can reduce pest infestation on host plants, partly by altering the volatile environment, while potentially providing farmers with additional income^47^. One of the mechanisms underlying this strategy involves the alteration of the volatile environment surrounding host plants, thereby influencing pest behavior, including host location and selection, and potentially affecting pest survival^48,49,50^. The ability to locate a suitable host plant is critical for phytophagous pests^51^. This process relies heavily on using plant-emitted chemical cues for precise host identification, a strategy also employed by Lo^45^. Mixed cultivation of Sm with its congeners Stu and Sl is commonly observed in tropical and subtropical agroecosystems, providing an ecologically relevant context for investigating how hetero-specific plant neighbors influence pest–host interactions.

Our results suggest that such co-occurrences can influence the broader pest complex. The reduction in Lo infestation and oviposition under mixed culture conditions can be attributed, at least in part, to volatiles emitted by neighboring plants. Previous studies have demonstrated the potential of mixed cropping for Lo management by cultivating Sm alongside fennel (*Foeniculum vulgare*), coriander (*Coriandrum sativum*), cowpea (*Vigna unguiculata*), marigold (*Tagetes* spp.), and lemongrass (*Cymbopogon* spp.), and radish (*Raphanus sativus*)^49,48,9,52,38^. While these studies highlight the pest management potential of taxonomically distant companion plants, their extensive interspecific differences can complicate the identification of specific traits governing insect host selection. In contrast, studying the co-occurrence of closely related species offers an opportunity to minimize broad phylogenetic differences while retaining variation in ecologically relevant traits, including volatile chemistry.

Comparative analysis of volatile profiles across the *Solanum* congeners revealed distinct species-specific patterns, with Sl exhibiting the greatest volatile richness. Preferred hosts’ (Sm and Sto) profiles were dominated by benzenoids and lacked terpenes, whereas the less-preferred Stu and Sl produced terpene-rich blends. However, Si was also strongly avoided despite the absence of terpenes, suggesting that avoidance may result either from the presence of deterrent cues or from the absence of attractant cues^53,54^. Correlation data and MLR results suggested that only one volatile, (-)-β-caryophyllene, was negatively associated with Lo abundance. (-)-β-caryophyllene was detected in Stu and Sl headspace, but not in the preferred Sm and Sto. Thus, (-)-β-caryophyllene emerged as a candidate Lo deterrent.

On the contrary, Bt, Tu, and Sli were found to be positively associated with (-)-β-caryophyllene. A single compound that serves as both an attractant and a repellent for different animals can be readily observed in the environment. For instance, the same compound methyl salicylate inhibits oviposition by the moth *Mamestra brassicae* (Lepidoptera), and promotes oviposition of the predatory lacewing *Chrysoperla rufilabris* (Neuroptera)^55,56^. Likewise, guaiacol has been reported as an attractant for several insect species, including *Microplitis demolitor* (Hymenoptera) and *Coleomegilla maculata lengi* (Coleoptera), while exhibiting repellent properties against *Cydalima perspectalis* (Lepidoptera)^57,58,59^. Previous reports by Sadeh *et al*. (2017) and Gouda *et al*. (2024) of (-)-β-caryophyllene acting as an attractant of Bt support the positive association of this volatile with Bt occurrence^60,61^.

(-)-β-caryophyllene complementation in Lo-preferred hosts such as Sm and Sto was found to reduce Lo oviposition by >90%. This confirmed its role in Lo oviposition deterrence. Such oviposition deterrence by the terpene (-)-β-caryophyllene was consistent with our earlier-discovered deterrent, geraniol^45^.

The contrasting associations of (−)-β-caryophyllene with Lo and Bt abundance suggest a potential chemical cue-mediated ecological trade-off in diversified cropping systems. Chemical cues that deter certain herbivores may favor others^62^. Thus, when implementing mixed culture strategies aimed at suppressing a specific pest, it is important to consider their effects on the broader pest complex.

## Conclusion

Our study demonstrates that congeneric crop diversification can reshape the Sm pest complex and provides an approach for identifying agriculturally useful chemical traits. By integrating field observations, chemical profiling, and behavioral assays, we identified (−)-β-caryophyllene as an effective oviposition deterrent against Lo. These findings highlight the potential of exploiting naturally occurring plant volatiles in IPM while emphasizing the need to consider the entire pest complex. Further field-level validation of (−)-β-caryophyllene, including its efficacy, formulation, and effects on non-target organisms, could facilitate its practical application in Sm pest management.

## Supporting information

Ghosh et. al_Supplementary figures

Ghosh et. al_Supplementary tables

## Acknowledgements

Authors thank the Education Ministry of India for financial support for the GC-MS/FID system. RG and GB thank the Council of Scientific and Industrial Research, India, for the PhD fellowships; KD thanks the Department of Biotechnology, India, for the PhD fellowship; and AD thanks Science and Engineering Research Board, India, for the N-PDF fellowship. DMF and SKT thank the Indian Council of Agricultural Research (ICAR), Department of Agricultural Research and Education (DARE), Government of India, for financial support through institute funds. The authors thank the Indian Institute of Science Education and Research, Pune, for providing the on-campus field site, Er. Ganesh Pingalkar for field support, and Mr. Ganesh Pawar for help with field experiments.

## Author contributions

SP, RG, and DMF conceived and designed experiments. RG, KD, AD, SP, SKT, and DMF performed experiments, collected, and interpreted data. RG, KD, and GB conducted the statistical analyses. RG, KD, and SP wrote the manuscript with input from all the authors. SP acquired funds, administered the project, and supervised the research.

## Data Availability Statement

Data are provided in the supporting information (Datasheet 1).

