## Supplementary material for "Neighbors Matter: Congeneric *Solanum* species co-occurrence reshapes the eggplant pest complex and reveals (−)-β-caryophyllene as a *Leucinodes orbonalis* oviposition deterrent": Ghosh et. al_Supplementary figures

### Fig. S1

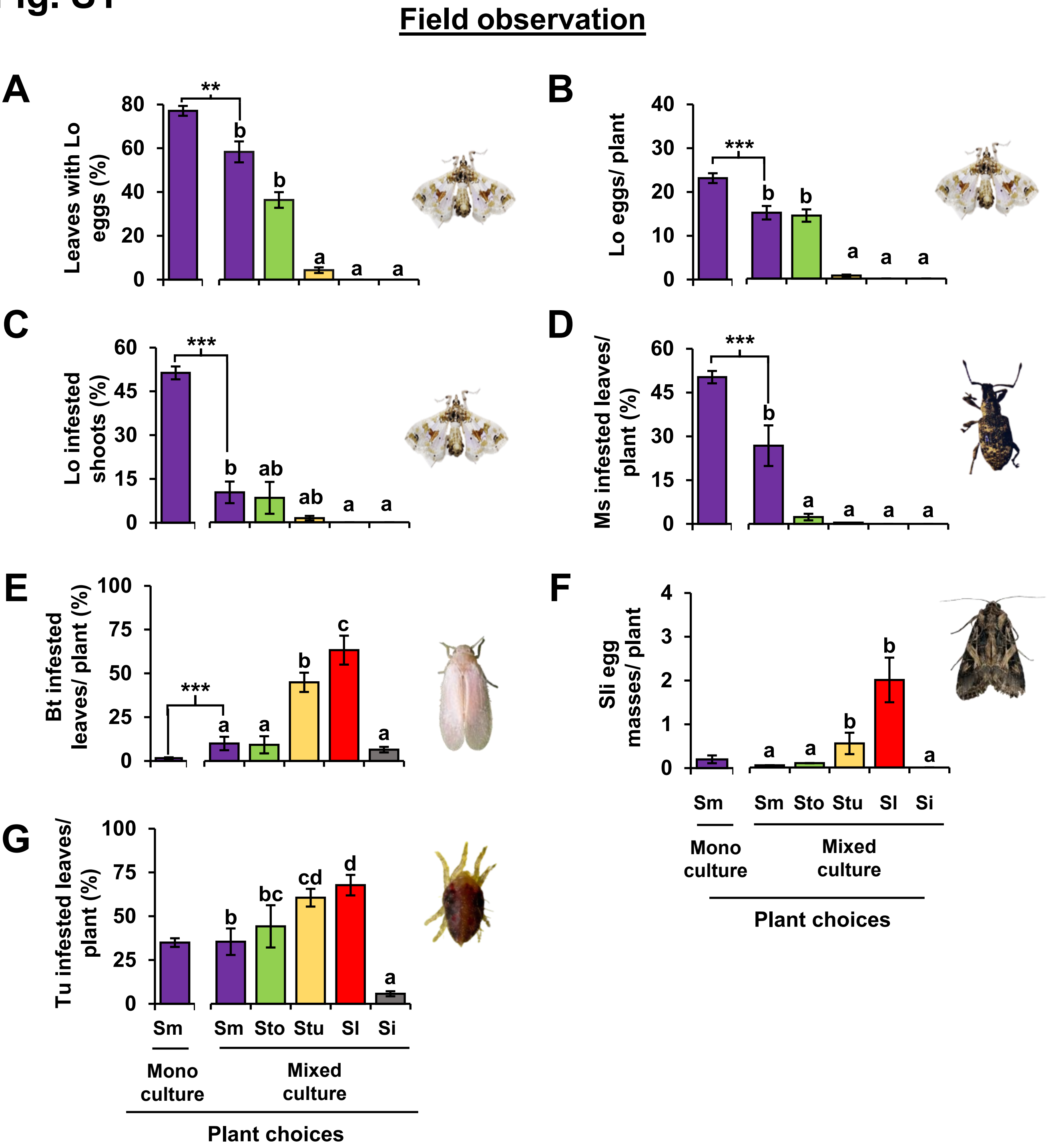


**Figure S1. Neighboring *Solanum* reduces *Leucinodes orbonalis* (Lo) and *Myllocerus* spp. (Ms) but increases *Bemisia tabaci* (Bt) infestation on *S. melongena* (Sm).** (A) Leaves (%) bearing Lo eggs ($X^2 = 74.63$, $P < 0.0001$); (B) eggs per plant ($X^2 = 73.64$, $P < 0.0001$); and (C) infested shoots (%) ($X^2 = 25.67$, $P < 0.0001$) on Sm grown under monoculture and mixed culture conditions. (D) Ms-devoured leaves per plant ($X^2 = 40.88$, $P < 0.0001$). (E) Bt-infested leaves per plant ($X^2 = 68.71$, $P < 0.0001$). (F) *Spodoptera litura* (Sli) egg masses laid per plant ($X^2 = 36.8$, $P < 0.0001$). (G) *Tetranychus urticae* (Tu) infested leaves per plant ($X^2 = 60.94$, $P < 0.0001$). Lowercase letters represent significant differences ($P \leq 0.05$) determined using the Kruskal-Wallis test followed by Dunn's post hoc test with Bonferroni correction; asterisks indicate significant differences calculated using Student's two-tailed *t*-test (n= 20; **≡ $P < 0.01$; ***≡ $P < 0.001$). Sto- *S. torvum*, Stu- S. tuberosum, Sl- *S. lycopersicum*, Si- *S. indicium.*

### Fig. S2

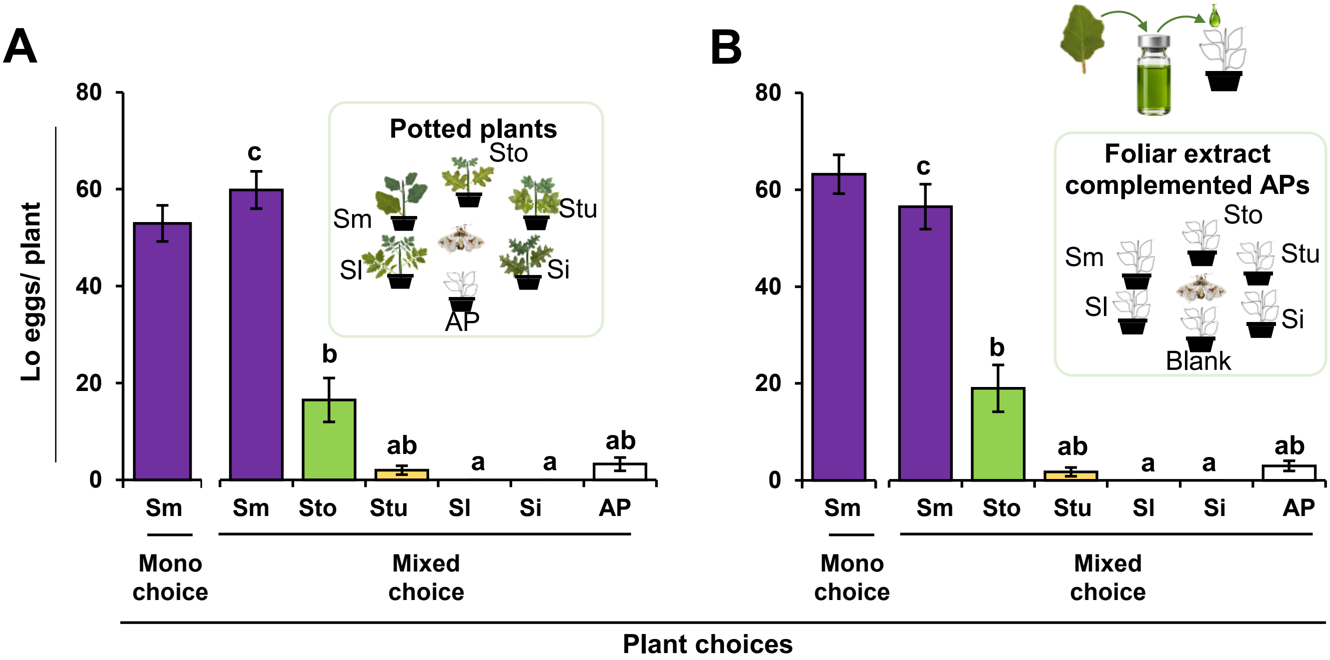



**Figure S2. Lo oviposition mimic the field pattern in the controlled environment.** Lo eggs per potted plant (A; $X^2 = 33$, $P < 0.0001$) and artificial plant (AP) complemented with foliar extract (B; $X^2 = 54.04$, $P < 0.0001$) in a controlled environment, monoculture vs. mixed culture conditions.
